# Neural entrainment, beat and metrical processing for multisensory rhythms

**DOI:** 10.64898/2026.12.06.771772

**Authors:** Tommaso Zampini, Ramesh Balasubramaniam

## Abstract

Musical rhythm perception relies on the capacity to extract structured temporal regularities, such as beat and meter, enabling predictive timing and spontaneous synchronization with rhythmic input. Whole-brain frequency-tagging electroencephalography (EEG) studies have demonstrated selective neural tracking of beat- and meter-related periodicities during passive listening, even in the absence of explicit rhythmic cues, providing strong evidence for neural entrainment as a core mechanism underlying rhythmic prediction. While neural entrainment has traditionally been investigated within the auditory domain, recent work highlights that visual rhythmic stimuli successfully drive neural tracking of beat and meter. Consequently, a multisensory approach integrating temporally aligned visual flashes with auditory input provides a comprehensive framework to examine cross-modal integration. This allows us to determine whether combining these distinct processes enhances temporal representation and sensorimotor coupling. In the present study, we aim to explore how sensory modality (auditory vs. audiovisual) and metrical structure (binary vs. ternary) modulate neural entrainment to the beat and its related meter at 60 BPM. Whole-brain EEG analysis revealed strong neural entrainment at beat- and meter-related frequencies across modalities during imagery, peaking specifically at the frequencies corresponding to the imagined binary or ternary structure. Additionally, audiovisual presentation elicited stronger neural responses than auditory stimuli, with spatial distributions distinctly engaging occipital regions for the former and auditory-motor networks for the latter. Together, these findings illustrate how multimodal integration modulates neural entrainment to beat and meter during meter imagery, advancing our understanding of the multisensory mechanisms underlying predictive timing and musical rhythm perception.

## Introduction

Entrainment represents one of the fundamental processes for explaining how the brain processes rhythms in music and other periodic event-driven stimuli (Ross & Balasubramaniam, 2014). Broadly defined as the alignment of one or more oscillating systems to an external rhythm (Lakatos et al., 2019), rhythmic entrainment in humans operates across both physical and neural levels (Lakatos et al., 2019; Ross & Balasubramaniam, 2014). Physical entrainment generally refers to the overt, voluntary or involuntary temporal synchronization of bodily movements and motor effectors (e.g., tapping or swaying) to an external periodic beat (Repp, 2005; Ross & Balasubramaniam, 2014). By contrast, neural entrainment describes the synchronization of ongoing brain oscillations with the temporal regularities of periodic external stimuli (Harding et al., 2025; Lakatos et al., 2019; Large & Snyder, 2009). Crucially, although this process is tightly coupled with the motor system, it can occur even in the absence of overt movement (Ross & Balasubramaniam, 2014).

The concept of neural entrainment is often associated with the Neural Resonance Theory (NRT), suggesting that our neural oscillatory dynamics naturally amplify stable periodicities, allowing listeners to extract hierarchical metrical organization from complex rhythmic inputs (Snyder et al., 2024). According to this view, rhythm perception is not merely the result of a passive sensory encoding process (Grahn, 2012a; Large & Snyder, 2009), but it reflects active resonance between external rhythmic structures and intrinsic oscillatory dynamics (Large et al., 2023). These notions align with entrainment models which predict that neural activity during rhythm perception may reflect both the direct tracking of stimulus periodicities (Rajendran et al., 2017) and predictive representations of rhythmic structures (Harding et al., 2025).

A foundational electroencephalography (EEG) study by Nozaradan et al. (2011) addressed the challenge of separating these distinct processes using a whole-brain frequency-tagging approach. When presenting 2.4 Hz auditory rhythmic patterns, the authors observed steady-state evoked potentials (SS-EPs) at both the beat frequency and its subharmonics. Crucially, the same SS-EPs persisted during an imagery condition, where participants were asked to merely imagine binary (*f*/2) or ternary (*f*/3; 2*f*/3) meters over an unaccented beat pattern. Subsequent studies confirmed that entrainment also emerges at harmonic subdivisions (Nozaradan, 2014; Nozaradan et al., 2012), aligning with NRT’s view that neural entrainment reflects a complex perceptual process integrating rhythmic features into temporally organized patterns (Harding et al., 2025; Tal et al., 2017). The emergence of these neural signatures at frequencies absent from the physical stimulus established evidence for a higher-order resonance process occurring during rhythm perception.

Beyond the auditory system, maintaining these internal metrical representations also involves the sensorimotor network (SMN; Cheng et al., 2022). Neuroimaging studies confirmed that rhythm perception during passive listening and motor imagery (Proksch et al., 2020; Zampini et al., 2026; Zatorre et al., 2007) activate areas including the basal ganglia, supplementary motor area (SMA), and premotor cortex (PMC), even when movement is not executed (Chen et al., 2008; Fujioka et al., 2010; Gordon et al., 2018; Grahn & Brett, 2007). This evidence of audio-motor coupling during passive listening aligns with the Action Simulation for Auditory Prediction (ASAP) hypothesis, suggesting that the motor system simulates periodic actions to generate and project temporal predictions to auditory cortices (Merchant et al., 2015; Patel & Iversen, 2014). However, because beat-related frequencies are physically embedded in rhythmic stimuli, separating emerging neural signatures from internal meter representations and acoustic responses remains methodologically challenging (Fujioka et al., 2012; Nave et al., 2026; Nozaradan et al., 2018; Winkler et al., 2009).

One possible approach to contain this limitation may involve the modality of the stimuli presented. In particular, audiovisual (AV) stimuli can facilitate the perceptual organization of rhythmic structure by providing converging temporal cues across sensory modalities (Bauer et al., 2020; Lakatos et al., 2019). Comstock and Balasubramaniam (2022) also reported that presenting periodic visual flashes on beat elicits stronger phase-locked neural entrainment than auditory listening only (AO). Coupling periodic visual cues with synchronized auditory beats can significantly amplify SS-EP responses, increase phase-locking regularity and engage multiple neural networks (Ávila, 2026). AV stimulation may therefore represent an effective method to stabilize internal metric representations and facilitate predictive timing mechanisms across sensory modalities (Bauer et al., 2020; Comstock & Balasubramaniam, 2022; Grahn, 2012b; Levitin et al., 2018).

Building on this evidence, the present study aims to evaluate how AO and AV stimuli modulate neural entrainment during meter imagery, examining whether motor network activity is differentially engaged by multimodal integration. We hypothesized that internally maintained metric representations during an imagery condition would drive significant neural entrainment at beat- and meter-related frequencies across modalities, distinguishing pure SS-EPs from noise (Nozaradan et al., 2011). We further predicted that entrainment amplitude would be modulated by metrical structure, describing stronger neural responses at the specific frequencies associated with binary or ternary imagery. Additionally, we expected AV stimulation to elicit stronger neural entrainment than AO stimulation by engaging occipital neural activations for AV and auditory-motor for AO.

## Methods

### Participants

A sample (N = 23; mean age: 21.13 ±2.94 years) was selected for the present work, in line with prior EEG research using comparable repeated-measures designs investigating rhythm perception, neural entrainment, and sensorimotor engagement during music processing (Comstock & Balasubramaniam, 2022; Nave et al., 2026; Nozaradan et al., 2011). Participants were all right-handed, reported normal or corrected-to-normal vision, normal hearing, and no history of neurological, auditory, or motor impairments that would interfere with EEG recording. Prior to participation, all individuals provided informed consent in accordance with the Declaration of Helsinki, and all procedures were reviewed and approved by the UC Merced Institutional Review Board (IRB).

### Experimental Design

The experiment was designed and controlled using Paradigm™ software (version 2.5.0.68). Continuous EEG was recorded throughout the session, which was divided into an auditory-only (AO) block followed by an audiovisual (AV) block in a fixed order (Fig. 1). Participants first completed the AO block starting with a 30-second cross-fixation resting baseline, followed by a 33-second unaccented isochronous 60 BPM (1 Hz) metronome. This established a baseline measure for neural entrainment to unaccented pulses. Participants then completed five consecutive trials of the binary meter task. To establish the binary metrical dimension, the 1 Hz beat was grouped into 2-beat cycles (a strong-weak metrical structure), yielding a target meter frequency of 0.50 Hz (*f*/2). Each trial was split into two phases: (1) a meter-presence phase, where accents were physically embedded on every second beat to establish this binary framework; (2) meter-imagery phase, where physical accents were removed and participants mentally sustained the 2-beat metrical structure over the unaccented beats (metronome), (Fig. 1b). After recording a second cross-fixation and metronome baselines, an analogous procedure was presented for the ternary meter task. Here, the metrical dimension shifted to a 3-beat cycle (a strong-weak-weak structure), yielding a target meter frequency of 0.33 Hz (*f*/3) and harmonics at 0.67 Hz (2*f*/3), (Fig. 1c). To ensure participants thoroughly understood these metrical dimensions and instructions, we asked them to practice before recording, tapping their hands synchronously with the imposed meters (Nozaradan et al., 2011).

**Figure 1.**
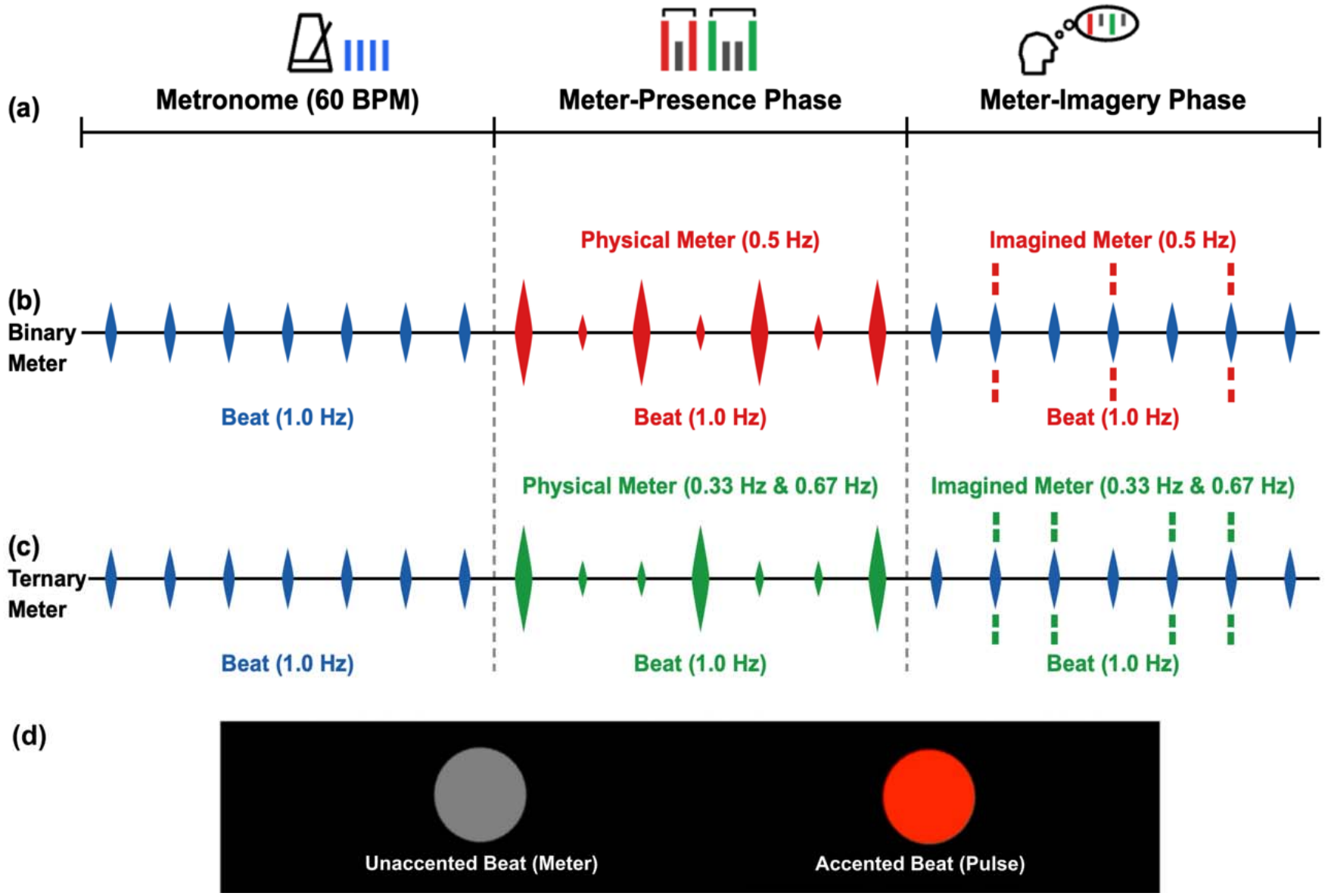
Experimental design of the rhythmic stimulation task. (a) Each block structure: Metronome condition (isochronous pulses at 60 BPM/1 Hz), followed by either a binary- or ternary-meter block in a Meter-Presence Phase (physically accented beats) and a Meter-Imagery Phase (unaccented beats) where participants mentally imposed the metrical structure (dashed lines). Time series of the auditory stimuli are shown for the binary meter condition (b) and ternary meter condition (c), illustrating the presence of physical meter during the Meter-Presence phase. Target frequencies at the beat rate (1 Hz; blue), binary meter rate (0.50 Hz; red), and ternary meter and harmonic rates (0.33 Hz and 0.67 Hz; green). (d) In the AV block, auditory stimuli were accompanied by synchronized visual cues on a black background: a red circle marked accented beats, and a gray circle marked unaccented beats.

After completing the entire AO block and a five-minute rest period, participants completed the AV block, with the exact same fixed sequence: an initial fixation cross and AV 60 BPM metronome, five AV binary trials, a second fixation cross and AV metronome, and five AV ternary trials. During the AV meter-presence phases, temporally synchronized visual cues were presented centrally on the screen, reinforcing the metrical dimensions. Specifically, red circles appeared simultaneously with the accented downbeats, while gray circles marked the unaccented weak beats (Fig. 1d). When transitioning into the AV meter-imagery phase, the physical AV accents were removed, where the visual cues shifted to a uniform sequence of red circles on every beat.

### Stimuli

The experiment utilized six distinct 33-second stimuli: three AO tracks and three AV presentations. All rhythmic sequences were standardized to a 60 BPM tempo (Tal et al., 2017), corresponding to a fundamental 1 Hz beat frequency (Nozaradan et al., 2011). The auditory sequences were generated in MATLAB R2026b (MathWorks, Natick, MA) using custom scripts. The base tone was synthesized using a 1000 Hz sine wave multiplied by a sharp exponential decay envelope. Amplitude multipliers were then applied to the 1 Hz beat arrays to generate an unaccented isochronous baseline, an accented binary meter, and an accented ternary meter; all used in the Meter-Presence Phase.

For the AV blocks, these acoustic tracks were paired with temporally synchronized visual stimuli, utilizing red circles to denote accented downbeats and gray circles to indicate unaccented weak beats. The integration and presentation of the multimodal cues were controlled entirely through the Paradigm software environment.

### EEG collection and cleaning

Participants were familiarized with the EEG setup prior to data collection. Continuous EEG was recorded using a 32-channel ANT Neuro Waveguard cap (international 10-20 system) with sintered Ag/AgCl electrodes (Asalab amplifier and Asalab recording software). The EEG cap was positioned using standard fiducials, centering Cz at the midpoint between the nasion and inion. Data were sampled at 1024 Hz. Scalp impedances were checked (±5 kOhm), and if higher impedances were detected, the participant’s hair was parted and the scalp gently rubbed to improve signal quality. Trial onsets were time-locked via event triggers sent from Paradigm to Asalab. During acquisition, all electrodes were referenced to CPz, with the ground electrode located at AFz. Because external electrooculogram (EOG) or physiological electrodes were not utilized, ocular and cardiac artifacts were exclusively isolated and removed during offline processing via ICA, automated component classification (*ICLabel*) and subsequent visual inspection of component time courses (Delorme & Makeig, 2004).

All preprocessing and analysis steps were conducted in MATLAB R2026b (MathWorks, Natick, MA) using the EEGLAB toolbox (Delorme & Makeig, 2004). Once EEG datasets were uploaded (*pop_loadset*), electrode locations were imported (*pop_chanedit*), and noisy channels were identified via visual inspection. These were interpolated using spherical splines (*pop_interp*; mean ± SD channels removed = 1.55 ± 1.21). The continuous data were then re-referenced to a common average (*pop_reref*). Event markers were systematically inspected and cleaned to ensure consistent labeling across datasets. Data were then filtered (*pop_eegfilt*) with a 0.1 Hz high-pass and a 500 Hz low-pass cutoff (Nave et al., 2026; Nozaradan et al., 2011). Following this, initial eye blinks/saccades and muscles artifacts were removed using independent-component analysis (ICA; *pop_runica*) on each participant’s dataset (Bell & Sejnowski, 1995; Delorme et al., 2007; Jung et al., 2000). ICs were evaluated (*Viewprops* plugin) and visually inspected (*pop_viewprops*). Single components were rejected if the automated artifact probability exceeded 80% for eye, heart, muscle, or channel noise and, upon expert review, the topographies confirmed the classification (mean ± standard deviation number of ICs removed = 3.73 ± 1.10; Delorme & Makeig, 2004). Finally, the cleaned continuous data were segmented into condition-specific epochs (*pop_epoch*). To eliminate initial transient auditory evoked potentials (Saupe et al., 2009) and allow the metrical framework to stabilize into a steady-state neural entrainment system (Regan, 1989; Repp, 2005), we epoched (*pop_select*) our data to 30-second segments (+1 to +31 seconds relative to stimulus onset). Given our binary and ternary meters, this precise 30-second duration also ensured that the analysis window contained an exact integer number of 5 metrical cycles (6-second each). All 32 scalp electrodes were retained for the frequency analysis to capture broad neural entrainment topographies.

### Analyses

#### Channel-Level Analysis

To quantify whole-scalp neural entrainment, we averaged our epochs across trials from the time domain into the frequency domain using a discrete Fourier transform (FFT). Given our binary and ternary metrical structures, the precise 30-second window size integrated exact 5 metrical cycles (6 seconds each), with a frequency resolution of 0.033 Hz (1/3 Hz). To isolate stimulus-driven SS-EPs from broadband background EEG noise, a frequency-domain noise-subtraction protocol was applied (Nozaradan et al., 2011). Specifically, the mean amplitude of neighboring bins located ±2 to ±4 bins away (±0.067 to ±0.133 Hz) was subtracted from each target frequency bin. Under this baseline-subtracted metric, a value of zero indicates amplitude at the same local background noise level, whereas positive values indicate selective spectral enhancement above the immediate frequency neighborhood. These noise-subtracted spectra were then averaged across all 32 scalp channels, and final amplitude values were extracted directly from the exact target frequency bins defined by the acoustic structure of the stimuli: 1 Hz (beat frequency), 0.50 Hz (binary meter), 0.33 Hz (ternary meter), and 0.67 Hz (ternary harmonic). For visualization interests, we applied an outlier rejection threshold to grand-averages (± 3 SD) and approximated spectral curves at zero, keeping raw amplitudes for formal statistical testing. To evaluate the spatial distribution of sensor-level entrainment across the scalp, grand-average electrode-level topographies were computed for both AO and AV modalities (Figs 4, 5). Negative noise-subtracted values were clipped at zero (noise-floor baseline) to replicate spectra plots to reflect pure entrainment above noise (Nozaradan et al., 2011).

#### IC-based Topography Analysis

While channel-level amplitudes effectively capture the global strength of entrainment, we conducted an IC-based topography analysis (*topoplot*) to investigate the driving source of activity across conditions and modalities (Cheng et al., 2022). Following initial artifact rejection (≥80%), the remaining components were screened (*ICLabe*l; Pion-Tonachini et al., 2019) to isolate high-confidence cortical sources (brain probability ≥ 50 %; artifact probabilities ≤ 35%). In order to guarantee homogeneity for each valid brain IC among our analyses, we applied the same frequency resolution (0.033 Hz) and noise-subtraction parameters (± 2 to ± 4 bins). For each participant and condition, the single IC exhibiting the maximum noise-subtracted amplitude at the task-relevant target frequencies (1 Hz for metronome; 0.50 Hz for binary imagery; 0.33 Hz and 0.67 Hz for ternary imagery) was selected as the primary neural driver (Fig. 6).

#### Statistical analysis

All statistical analyses were conducted in RStudio (Version 2026.05.0+218). Raw noise-corrected amplitude values were extracted in MATLAB at each target frequency for the metronome, binary imagery, and ternary imagery conditions separately. Prior to group-level analyses, extreme outlier values exceeding ± 3SD from the group mean within each condition, modality, and frequency of interest were excluded. Because these exclusions were applied on each test, the degrees of freedom fluctuate across specific conditions. Three sets of analyses were performed: (1) to determine whether meter imagery entrainment significantly exceeded the background noise level, one-tailed one-sample t-tests (*t.test* function) compared noise-corrected amplitudes against zero (Amplitude > noise-floor baseline) for each condition, modality, and frequency of interest (Nave et al., 2026; Nozaradan et al., 2011). Cohen’s *d* was calculated as a measure of effect size (*effectsize*). (2) To examine whether entrainment amplitude differed across conditions within each modality, one-way repeated-measures ANOVAs (*ez*) were conducted separately for the AO and AV blocks at each frequency. Effect sizes were reported by partial eta squared values (*ηp²*) and degrees of freedom were adjusted using the Greenhouse-Geisser correction for any violations of sphericity (Nozaradan et al., 2011). Significant ANOVA main effects were followed by post-hoc pairwise comparisons across the three condition pairs (Metronome vs. Binary, Metronome vs. Ternary, and Binary vs. Ternary) using two-tailed paired *t*-tests (α =.05) with Cohen’s *d* computed for pairwise effect sizes. (3) To assess the effect of modality, two-tailed paired *t*-tests compared AO and AV amplitudes for matched conditions at each frequency of interest.

## Results

### Neural entrainment during meter imagery tasks

Significant above-zero (noise-floor baseline) entrainment was observed at the beat frequency (1 Hz) in the AO condition for the metronome (*t*(22) = 2.70, *p* = .007, *d* = 0.56), binary imagery (*t*(22) = 7.57, *p* < .001, *d* = 1.58), and ternary imagery (*t*(22) = 6.64, *p* < .001, *d* = 1.38). In the AV condition, all three conditions produced significant amplitude at 1 Hz: metronome (*t*(22) = 5.75, *p* < .001, *d* = 1.20), binary imagery (*t*(21) = 6.39, *p* < .001, *d* = 1.36), and ternary imagery (*t*(21) = 5.48, *p* < .001, *d* = 1.17). At the ternary harmonic frequency (0.67 Hz), a significant above noise-level response was found exclusively in the AO ternary imagery condition (*t*(21) = 3.44, *p* = .001, *d* = 0.73), with no other conditions reaching significance at this frequency. Reliable above noise-level responses were also observed at the binary meter frequency (0.50 Hz) in both the AO binary imagery condition (*t*(22) = 2.78, *p* = .005, *d* = 0.58) and the AV binary imagery condition (*t*(21) = 2.45, *p* = .012, *d* = 0.52), and at the ternary meter frequency (0.33 Hz) exclusively in the AO ternary imagery condition (*t*(22) = 1.75, *p* = .047, *d* = 0.37). Both AO and AV metronome conditions produced negative amplitudes at 0.33 Hz (*t*(22) = -3.12, *p* = .998, *d* = -0.65 and *t*(22) = -4.51, *p* > .999, *d* = -0.94, respectively). Negative amplitudes were also observed at 0.50 Hz for the AO metronome (*t*(22) = -2.43, *p* = .988, *d* = - 0.51), AV metronome (*t*(22) = -1.61, *p* = .939, *d* = -0.34), and AV ternary imagery (*t*(22) = -1.33, *p* = .902, *d* = -0.28), (Figs 2, 3). Overall, beat-frequency entrainment during meter imagery was consistently and robustly significant across modalities. Meter-specific frequency responses showed significant effects at 0.33 Hz and 0.67 Hz for AO ternary imagery, and significant binary meter frequency responses (0.50 Hz) emerged in both AO and AV binary imagery.

**Figure 2.**
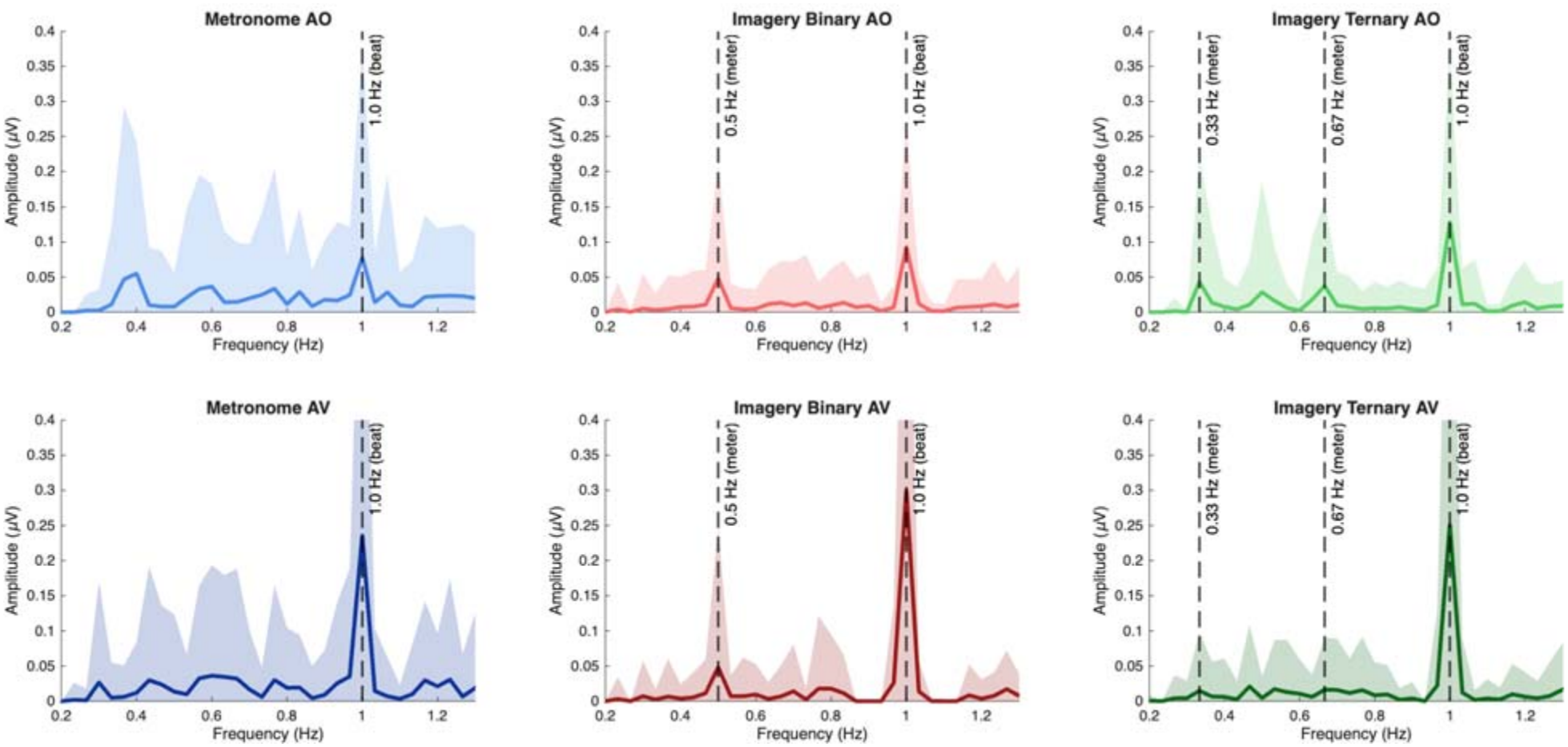
Group-level EEG frequency-tagging spectra. Each panel displays the grand-average noise-corrected amplitude spectrum averaged across all scalp electrodes for single conditions (solid-colored lines; below-noise values clipped at zero for visualization) with shaded ribbons indicating variability. The top row shows AO conditions, and the bottom row shows AV conditions across the unaccented Metronome (blue), Binary imagery (red), and Ternary imagery (green) tasks. Dashed vertical lines mark the task-relevant target frequencies: 0.50 Hz (binary meter), 0.33 Hz (ternary meter), 0.67 Hz (ternary harmonic) and 1.0 Hz (beat). A prominent beat-frequency peak at 1.0 Hz is visible across all conditions and is notably larger during AV than AO stimulation. Selective meter-specific peaks emerge at 0.50 Hz during both AO and AV binary imagery, whereas ternary meter (0.33 Hz) and harmonic (0.67 Hz) peaks are evident during AO ternary imagery and attenuated during AV ternary imagery.

### Metrical condition modulates entrainment amplitude within each modality

Repeated-measures ANOVAs examining condition differences within the AO block revealed significant main effects. At 0.33 Hz (*F*(1.31, 27.61) = 9.23, *p* = .003, *ηp²*= .305), post hoc comparisons showed that the ternary imagery condition differed significantly from both the metronome condition (*t*(21) = -3.42, *p* = .003, *d* = -0.73) and binary imagery (*t*(21) = -5.02, *p* < .001, *d* = -1.07), whereas the metronome condition did not differ significantly from binary imagery (*t*(21) = -1.33, *p* = .198, *d* = -0.28). At 0.50 Hz (*F*(2, 44) = 10.16, *p* < .001, *ηp²* = .316), the metronome condition differed from both binary imagery (*t*(22) = -4.19, *p* < .001, *d* = -0.87) and ternary imagery (*t*(22) = -2.72, *p* = .013, *d* = -0.57), reflecting the same pattern.

At 0.67 Hz (*F*(2, 42) = 8.85, *p* < .001, *ηp²* = .297), the ternary imagery condition differed significantly from both the metronome condition (*t*(21) = -3.87, *p* < .001, *d* = -0.83) and binary imagery (*t*(21) = -2.52, *p* = .020, *d* = -0.54), with ternary imagery showing genuinely positive above noise-floor amplitude, indicating selective enhancement of the ternary harmonic during ternary meter imagery. At 1 Hz (*F*(1.55, 34.16) = 4.02, *p* = .036, *ηp²* = .155), the ternary imagery condition differed from both the metronome condition (*t*(22) = -2.59, *p* = .017, *d* = -0.54) and binary imagery (*t*(22) = -2.14, *p* = .044, *d* = -0.45), with the binary and ternary imagery conditions producing higher beat-frequency entrainment than the metronome baseline (Figs 2,3).

**Figure 3.**
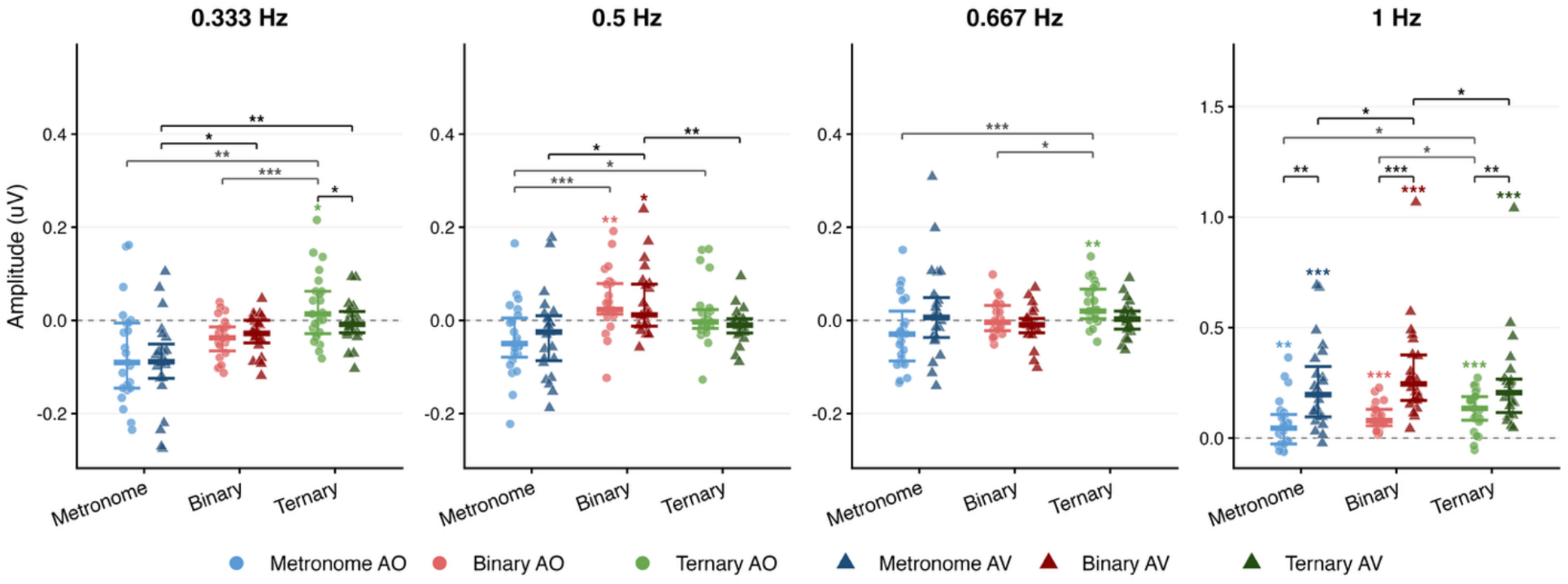
Individual subject amplitudes at target frequencies. Noise-corrected EEG amplitudes for the four target frequencies (0.33, 0.50, 0.67, and 1 Hz) across the metronome, binary imagery, and ternary imagery conditions. AO conditions are represented by circles, while AV conditions are marked by triangles. Group medians and interquartile ranges are represented by horizontal and vertical lines, respectively. Asterisks highlight significant above noise-floor baseline entrainment (one-sample t-tests), whereas brackets indicate significant differences between conditions or modalities (rm ANOVA and post-hoc paired t-tests; * p < .05, ** p < .01, *** p < .001).

**Figure 4.**
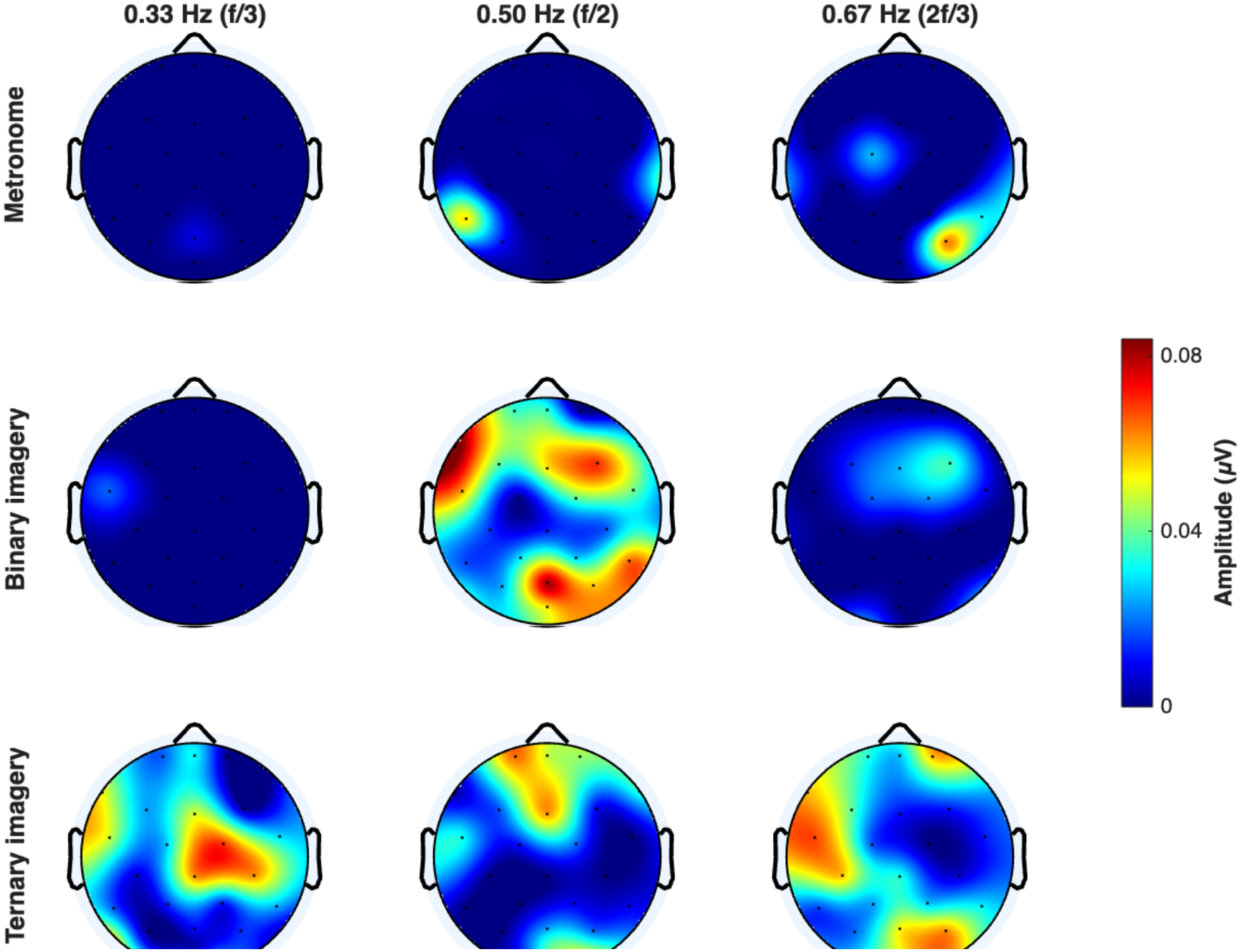
Group-average scalp topographies AO. Rows display the three metrical conditions: passive listening to the unaccented beat (Metronome), Binary imagery, and Ternary imagery. Columns display the extracted noise-subtracted amplitudes at the frequencies of interest: the ternary meter (0.33 Hz), binary meter (0.50 Hz) and the ternary harmonic (0.67 Hz). Note the emergence of focal fronto-central activation at the specific meter and harmonic frequencies corresponding to the active imagery task (e.g., at 0.50 Hz during binary imagery, and 0.67 Hz during ternary imagery). Values below the surrounding noise floor (negative noise-subtracted amplitudes) were clipped to zero for visualization purposes.

Within the AV block, significant main effects were found at 0.33 Hz (*F*(1.48, 31.15) = 8.20, *p* = .003, *ηp²* = .281), 0.50 Hz (*F*(1.32, 27.77) = 4.88, *p* = .027, *ηp²* = .189), and 1 Hz (*F*(1.55, 32.50) = 4.20, *p* = .033, *ηp²* = .167), whereas no significant main effect was found at 0.67 Hz (*F*(1.32, 27.76) = 1.50, *p* = .238, *ηp²* = .067). At 0.33 Hz, post-hoc tests showed that the metronome differed from binary imagery (*t*(21) = -2.45, *p* = .023, *d* = -0.52) and ternary imagery (*t*(21) = -3.39, *p* = .003, *d* = -0.72), again reflecting the strongly negative AV metronome activity rather than a genuine meter entrainment effect. At 0.50 Hz, binary imagery differed significantly from both the metronome condition (*t*(21) = -2.41, *p* = .025, *d* = -0.51) and ternary imagery (*t*(21) = 3.75, *p* = .001, *d* = 0.80). At 1 Hz, binary imagery differed significantly from both the metronome condition (*t*(21) = -2.52, *p* = .020, *d* = -0.54) and ternary imagery (*t*(21) = 2.43, *p* = .024, *d* = 0.52).

Our significant effects observed at the meter-specific frequencies (0.33 Hz, 0.50 Hz, and 0.67 Hz) confirm that these SS-EPs reflect internally generated representations of metrical structure, rather than merely stimulus-driven responses to the acoustic beat.

### Multimodal entrainment and spatial activations

Direct AO vs AV paired comparisons revealed significant modality differences at the beat level (Figs 2,3). At 1 Hz, AV presentation produced significantly higher amplitude than AO across all three conditions: metronome (*t*(22) = -3.62, *p* = .002, *d* = -0.75), binary imagery (*t*(21) = -4.36, *p* < .001, *d* = -0.93), and ternary imagery (*t*(21) = -2.98, *p* = .007, *d* = -0.64), indicating a broad cross-modal enhancement of beat-frequency entrainment. At the metrical frequencies, a significant AO vs AV difference was found at 0.33 Hz for ternary imagery (*t*(21) = 2.52, *p* = .020, *d* = 0.54) indicating stronger auditory entrainment, whereas no significant modality differences emerged at 0.50 Hz or 0.67 Hz.

#### Beat and Meter Topographies

Group-average scalp topographies confirmed distinct spatial distributions across AO and AV and metrical conditions (Figs 4, 5). In the AO block, channel-level entrainment at the beat frequency (1 Hz) exhibited a fronto-central distribution during all meter structures (Supplemental Fig. S1), consistent with auditory SS-EP responses originating in auditory cortices (Tal et al., 2017). However, this fronto-central activation emerged selectively at the task-relevant meter and harmonic frequencies during imagery tasks: at 0.50 Hz during binary imagery and at 0.33 Hz and 0.67 Hz during ternary imagery, remaining absent during the unaccented metronome (Fig. 4).

In the AV block, we observed stronger entrainment at the beat-frequency (1 Hz), characterized by a prominent occipital distribution across all three conditions (Supplemental Fig. S2), reflecting robust SSVEPs driven by the visual stimulation (Comstock & Balasubramaniam, 2022). At the meter-related frequencies, weaker distributed activity was observed at 0.50 Hz during binary imagery, whereas little above-baseline activity was evident at 0.33 Hz and 0.67 Hz during ternary imagery, mirroring the statistical results (Fig. 5).

**Figure 5.**
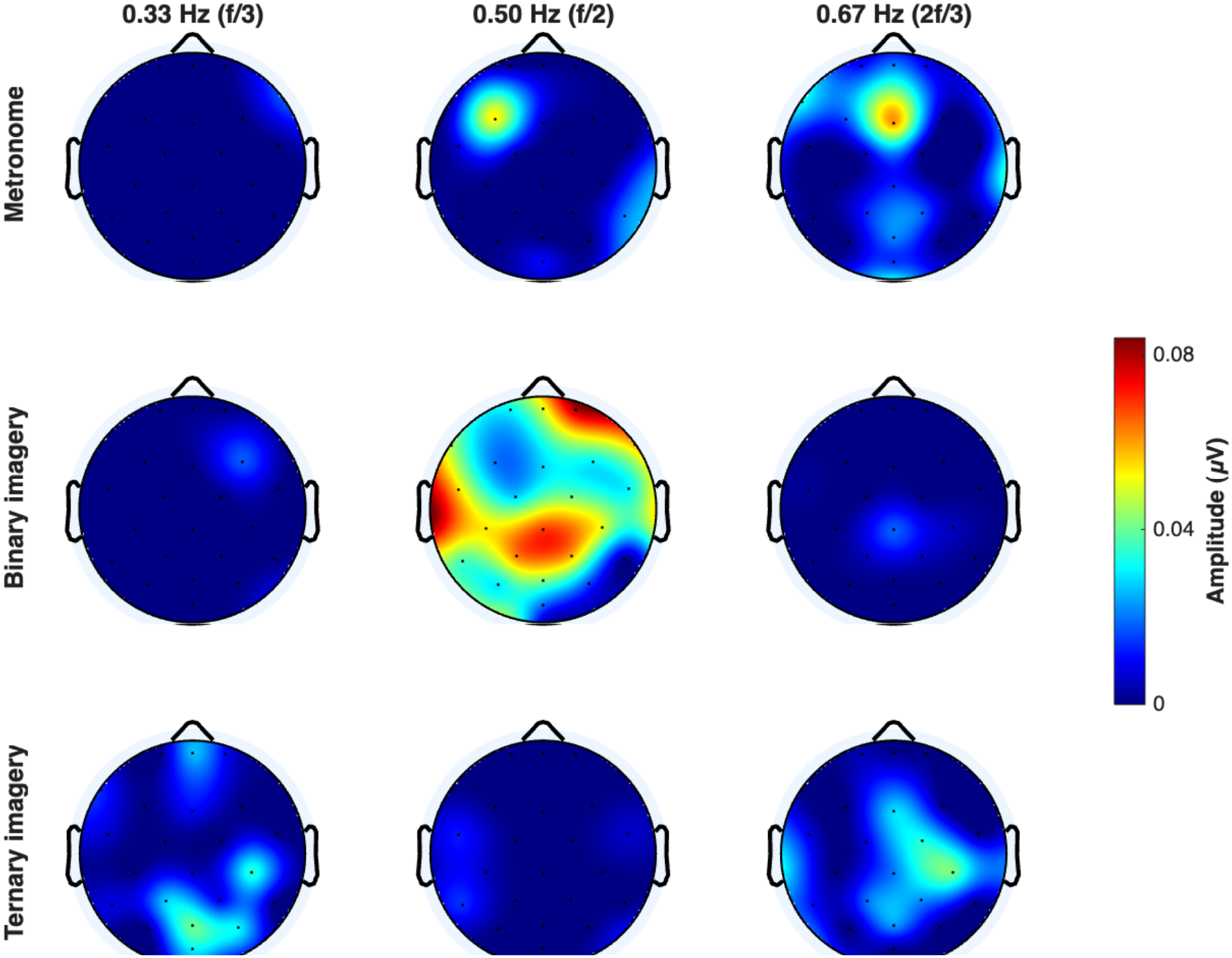
Group-average scalp topographies AV. Rows display the metrical conditions (Metronome, Binary imagery, Ternary imagery) and columns display the target frequencies (0.33 Hz, 0.50 Hz and 0.67 Hz) during AV stimulation. Values below the surrounding noise floor (negative noise-subtracted amplitudes) were clipped to zero for visualization purposes.

**Figure 6.**
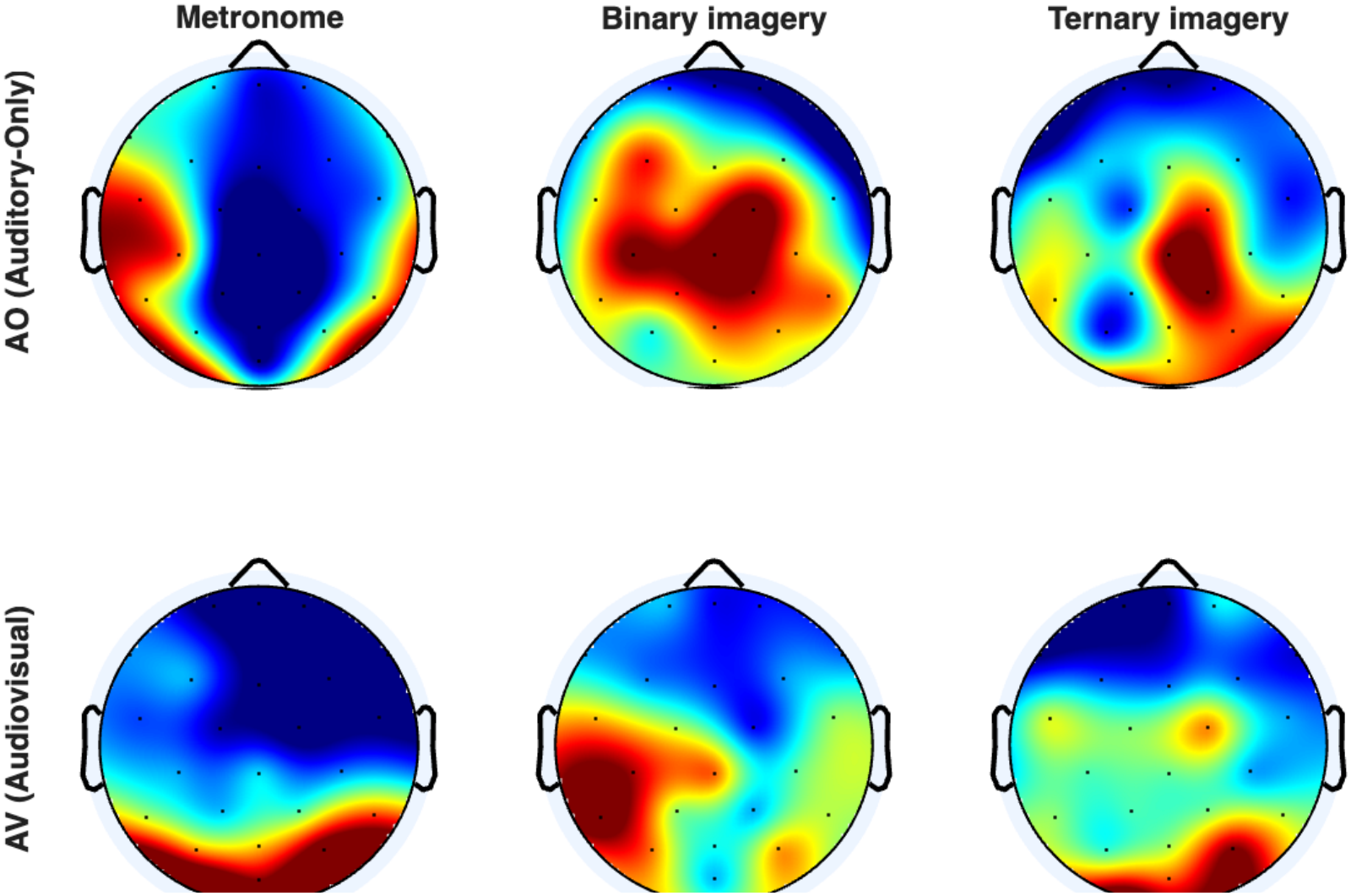
Group-average IC topographies. Scalp Maps for each experimental condition, showing the driving IC source of activity per metrical structures and modalities (columns: Metronome, Binary imagery, Ternary imagery) and sensory modality (rows: AO and AV). After ICLabel source screening, topographies show strong auditory and motor regions activity driving AO conditions and evident visual neural activity driving multimodal AV stimulations.

To further isolate the driving sources of this entrainment and directly test the spatial predictions of Hypothesis 3, we examined the IC topographies (Fig. 6). Consistent with our hypothesis, the ICs driving entrainment in the AO imagery task were observed at fronto-central regions, indicative of motor network engagement during internalized timing. In contrast, the primary neural drivers in the AV modality were strongly localized to the posterior-occipital regions across conditions. This confirms that while AV stimulation enhanced overall beat entrainment, it shifted the primary source of neural tracking to the visual cortex.

## Discussion

The present study investigated whether a multimodal presentation of rhythmic stimuli modulates neural entrainment during meter imagery using an EEG frequency-tagging approach. We examined whether neural entrainment during imagery exceeded the background noise level. Here, the most consistent finding was a robust beat-frequency entrainment observed at 1 Hz, which was significant across all imagery conditions and modalities. Because the 1 Hz beat was physically present in both the auditory metronome and the visual flashes, this response fundamentally reflects pure stimulus-driven SS-EPs elicited by the physical properties of the sensory input (Rajendran et al., 2017; Silberstein et al., 2001). This initial result supports one of the core findings from Nozaradan et al. (2011), demonstrating that noise-corrected EEG amplitude at physically present beat frequencies significantly exceeds the background noise level. However, when imagery tasks were performed, we also observed neural entrainment at binary- and ternary-meter periodicities, supporting the idea that beat-related entrainment is shaped by the metrical context in which it is embedded (Large & Snyder, 2009). Crucially, these findings align with two foundational frameworks: (1) the Neural Resonance Theory, proposing that neural oscillations not only track stimulus periodicities, but synchronize with rhythmically organized frequencies in the absence of external sensory accents (Large & Snyder, 2009; Snyder et al., 2024); (2) the Dynamic Attending Theory, suggesting that attentional fluctuations entrain to external rhythmic structures and generate temporal expectancies that persist beyond the raw physical properties of the stimulus (Large & Jones, 1999).

We examined whether internal metrical imagery modulated neural entrainment at meter-specific periodicities. Specifically, we tested whether the binary and ternary metrical conditions selectively enhanced entrainment at 0.50 Hz, and at 0.33 Hz and 0.67 Hz, respectively, during both AO and AV presentations. Our results within the AO block provided strong evidence of this condition-specific modulation, observable during ternary imagery at both the ternary meter (0.33 Hz) and ternary harmonic (0.67 Hz) frequencies, and during binary imagery at the binary meter frequency (0.50 Hz). This aligns with Nozaradan et al. (2011) and is consistent with subsequent frequency-tagging work demonstrating that meter-relevant frequencies are selectively amplified as a function of the listener’s perceptual interpretation of the rhythmic input (Nozaradan, 2014; Nozaradan et al., 2012; Tierney & Kraus, 2015). Interestingly, Cheng et al. (2022) reported that dynamic motor-auditory interactions are specifically involved in the imagination of hierarchical timing, recruiting motor planning networks even during passive listening. Similarly, recent work by Zalta et al. (2024) showed that neural dynamics of predictive timing during music listening involve rhythmic motor engagement reflected in the sensorimotor cortex, suggesting the motor system has an active role in beat prediction rather than passively receiving auditory signals (Grahn & Rowe, 2009; Patel & Iversen, 2014). Our IC-based topographies show fronto-central localized ICs driving entrainment in the AO imagery task (Fig. 6), confirming that the observed SS-EPs at meter and harmonic frequencies reflect active recruitment of sensorimotor networks to maintain a metric representation (Cheng et al., 2022; Patel & Iversen, 2014). This evidence may highlight the fundamental role of the SMA and related premotor structures, hypothesized to be responsible for generating and maintaining precise temporal predictions during passive listening (Cannon & Patel, 2021; Merchant et al., 2015; Zampini et al., 2026).

Our data also show a strong AV modulation of neural entrainment at the beat frequency, which partially supports our third and final hypothesis. At 1 Hz, AV stimuli produced significantly higher amplitude than AO presentation across all the meters (Figs 2, 3), driven by a distinct spatial shift toward posterior-occipital regions (Supplemental Fig. S2). This may suggest that visual rhythms not only enhance neural entrainment and predictive timing but also facilitate beat extraction (Celma-Miralles et al., 2016; Grahn, 2012b; Hove et al., 2013), though this multimodal stimulation effect failed to extend to the hierarchical metric structure. The absence of significant neural entrainment at meter frequencies may be due to the nature of the visual stimulus used; synchronized red and gray flashes may represent a constrained and arbitrary way of encoding metrical groupings compared to spatial or kinematic visual cues (Su, 2014).

When evaluating meter-specific responses across modalities, it is relevant to contextualize them within the large-scale replication conducted by Nave et al. (2026), who reported smaller effect sizes than the original Nozaradan et al. (2011) work. They concluded that one potential factor accounting for reliable detection of meter-specific entrainment may depend on high musical expertise. It should be noted that while our results suggest that meter-specific neural responses during imagery are genuinely present, maintaining these structures may require greater working memory and predictive resources than sustaining a simple beat-level pulse. Such cognitive processes may represent a significant challenge especially for non-musicians. While Nave et al. (2026) reported minimal moderation effects of musical training, prior evidence suggests that musicians may show stronger beat-related entrainment during imagery or continuation phases (Stupacher et al., 2017).

Despite the absence of physical accents at 0.33, 0.50 and 0.67 Hz, the emergence of neural activity at meter-specific frequencies during imagery points to an active, predictive mechanism rather than passive sensory tracking. Consistent with predictive processing and neural resonance frameworks, these subharmonic peaks may reflect the brain imposing an endogenous temporal structure onto an isochronous input, driving neural excitability at expected metrical downbeats (Koelsch et al., 2019; Large & Jones, 1999; Large & Snyder, 2009; Vuust & Witek, 2014). Such a process is thought to rely on a motor-to-auditory network, where sensorimotor dynamics shape hierarchical grouping even without overt movement (Cheng et al., 2022; Patel & Iversen, 2014; Rimmele et al., 2018). Different SS-EPs between binary and ternary imagery across modalities may reflect differences in hierarchical stability and cognitive demand. Binary grouping (*f*/2) forms a simpler and more stable ratio than ternary grouping (*f*/3 and 2*f*/3), requiring fewer working memory and attentional resources to maintain the metrical representation (Large, 2008; Large et al., 2015; London, 2012). This effect may explain why binary entrainment (0.50 Hz) remained robust across both AO and AV conditions, whereas ternary entrainment (0.33 Hz and 0.67 Hz) emerged exclusively during AO stimulation (Figs 2, 3).

While we hypothesized that AV stimulation would improve internal metric representations across modalities (Bauer et al., 2020), the unaccented 1 Hz AV flashes likely drove purely perceptual neural responses at the beat level (Supplemental Fig. S2). Rather than supporting internal grouping, these strong stimulus-driven SS-EPs may have interfered with the less stable ternary representation, disrupting sensorimotor predictions (Arnal & Giraud, 2012). These findings suggest that meter imagery operates through a dynamic balance between bottom-up entrainment and top-down sensorimotor prediction, where unaccented AV inputs reinforce beat-level perception but can constrain more complex metrical representations.

A more comprehensive extension of the present paradigm would manipulate the presence and modality of the ongoing pulse of reference. For example, in the current design, the isochronous metronome acted as a continuous temporal scaffold, meaning the imagery period was never entirely absent of rhythmic sensory cues. A continuation paradigm, in which all sensory inputs are removed, would more directly test the natural dynamics of internally generated meter representations (Graber & Fujioka, 2019; Jantzen et al., 2004; Merchant et al., 2015). Furthermore, while our study utilized synchronized AV stimuli, introducing a visual-only condition would help isolate the specific neural pathways supporting cross-modal rhythm (Celma-Miralles et al., 2016; Comstock & Balasubramaniam, 2022). By doing so, we could clarify whether the brain actively encodes visual signals into the auditory-motor system to sustain hierarchical metrical structures (Guttman et al., 2005). More broadly, multimodal stimulation is essential for understanding music and rhythm perception as real-world musical experiences, such as watching a performer’s or conductor’s movements alongside sound, are inherently audiovisual.

In conclusion, comparing unimodal and multimodal stimuli disentangles complementary mechanisms in rhythm perception: while AV presentation significantly enhances beat-level entrainment via occipital networks (likely driven by multimodal stimulation), the robust meter-specific entrainment observed during AO conditions highlights the critical role of the auditory-motor network. By successfully isolating these metrical frequencies during AO stimulation, we demonstrate that generating and actively maintaining hierarchical rhythmic representations fundamentally relies on sensorimotor regions. Ultimately, whereas AV cross-modal input reinforces basic temporal prediction, the higher-order processing of metrical hierarchies seems to remain tightly coupled to AO sensorimotor domains.

## Data Availability Statement

Data sets generated and analyzed during the current study are available from the corresponding author upon reasonable request.

## Author contributions

T.Z., and R.B. conceived and designed the research. T.Z. performed the experiment, analyzed the data, and prepared the figures. T.Z., and R.B. drafted the manuscript, which was then edited and revised by T.Z., and R.B. All authors interpreted the study’s results and approved the final manuscript version.

