## Supplemental Fig. S1; Supplemental Fig. S2 for "Neural entrainment, beat and metrical processing for multisensory rhythms"

**Supplementary Material**

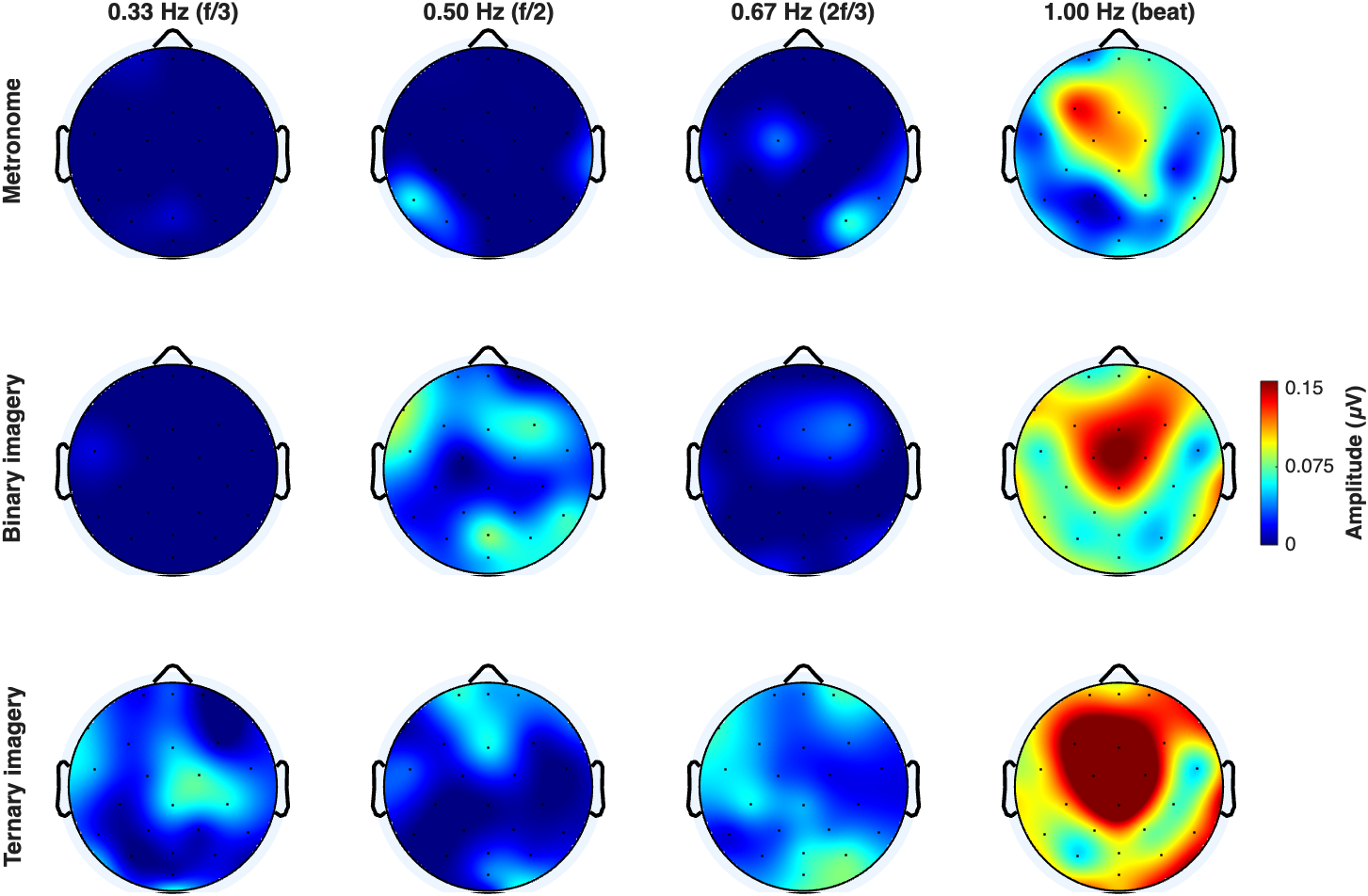

**Supplemental Figure S1. Group-average scalp topographies AO.** Rows display the three metrical conditions: passive listening to the unaccented beat (Metronome), Binary imagery, and Ternary imagery. Columns display the extracted noise-subtracted amplitudes at the frequencies of interest: the ternary meter (0.33 Hz), binary meter (0.50 Hz), ternary harmonic (0.67 Hz), and the beat frequency (1 Hz). Note the emergence of focal fronto-central activation at the specific meter and harmonic frequencies corresponding to the active imagery task (e.g., at 0.50 Hz during binary imagery, and 0.67 Hz during ternary imagery). Values below the surrounding noise floor (negative noise-subtracted amplitudes) were clipped to zero (noise-floor baseline) for visualization purposes.

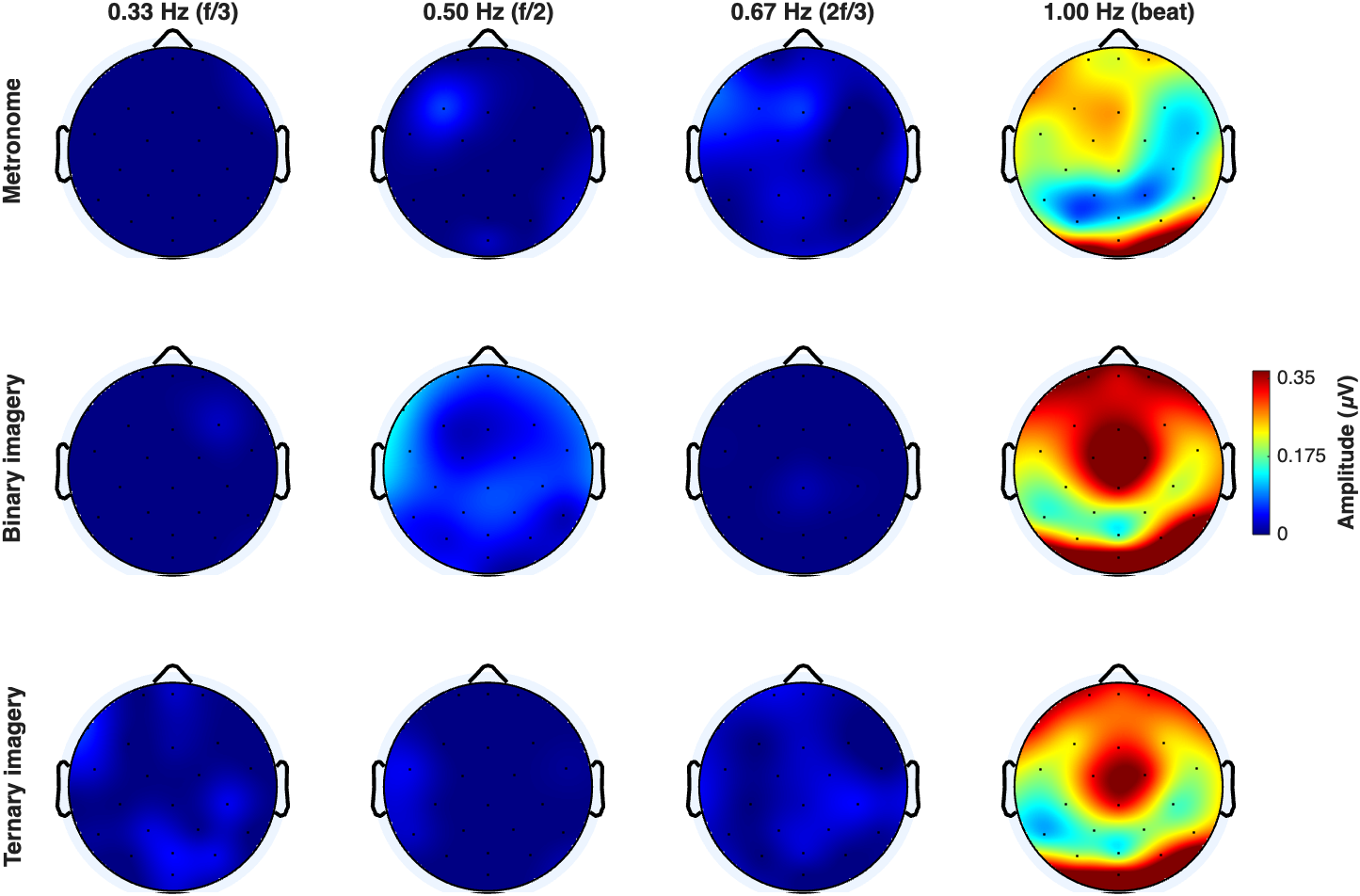

**Supplemental Figure S2. Group-average scalp topographies AV.** Rows display the metrical conditions (Metronome, Binary imagery, Ternary imagery) and columns display the target frequencies (0.33 Hz, 0.50 Hz, 0.67 Hz, 1 Hz) during AV stimulation. The AV beat (1 Hz) exhibits a massive central and posterior/occipital spatial distribution reflecting visual cortex entrainment. Negative noise-subtracted amplitudes are clipped to zero (noise-floor baseline) for visualization purposes.
